# Screening of diverse wild agrobacteria identifies strains that support high levels of plant transformation and shoot regeneration

**DOI:** 10.64898/2026.12.04.771508

**Authors:** Zachary Heinhold, Cathleen Ma, Ekaterina Peresmyslova, Parker Wheeler, Colette Richter, Chris Willig, Jeffrey C. Anderson, Steven H. Strauss, Greg S. Goralogia

**Author notes:** Correspondence: Greg Goralogia.

## Abstract

Agrobacteria-mediated transformation (AMT) is a foundational method in plant biotechnology, yet many plant species, including many woody species, remain recalcitrant to transformation. To address this bottleneck, we screened a phylogenetically diverse collection of over 100 wild agrobacteria strains, each modified to contain a fluorescent reporter gene for identifying transformed cells, across three *Populus* genotypes (within *Populus tremula* x *P. alba*, *Populus tremula* x *P. tremuloides*, and *Populus trichocarpa*), and a hybrid *Eucalyptus* genotype (*Eucalyptus grandis* x *E. urophylla*). Overlaying semantic segmentation and fluorescent reporter data from an established high-throughput phenomics pipeline, we quantified transformation and regeneration responses. Our initial screen of more than 100 strains revealed that specific lineages of virulence plasmids were more effective at facilitating transformation than others. We identified wild-type strains with rates of transformation comparable to that of a pathogenic progenitor of common laboratory strains, C58, and others that conferred a greater total area of shoot regeneration in the absence of exogenous plant growth hormones in the tissue culture media. Additionally, we identified strains which gave over 75% transformation efficiency (percent of explants giving rise to transgenic callus) in *Eucalyptus* and 35% in *Populus trichocarpa*. Strong strain-by-genotype interactions were observed in hybrid genotypes of *Populus*, including when acetosyringone was used to stimulate T-DNA transfer. A mixed strain co-transformation strategy that paired “shooty” wild strains and a disarmed reporter strain was effective in promoting shoot organogenesis. Selected strains, many of which have been disarmed in our laboratory, may enable improved transformation rates in diverse plant species.

## INTRODUCTION

The large majority of plant species remain highly recalcitrant to plant transformation and *in vitro* regeneration (Bennur et al. 2025). Woody plants, including many of the economically important genera of forest trees which are foundational to global biomass production and forest production industries (Georgieva et al. 2024; Mensah et al. 2026), are also notoriously difficult (Yevtushenko and Misra 2010; Wang et al. 2022); only a small number of genotypes are amenable to common plant biotechnology techniques (Song et al. 2019). Frequently, it appears that regeneration of transgenic cells is a limiting factor. However, in difficult species, including in most woody plants, both the rate of transgene integration and frequency of regenerable transgenic cells appear to be limiting. In addition, necrotic responses of host tissues to agrobacteria present major challenges for transformation improvement in multiple species (Hao et al. 2005; Pitzschke 2013; Maharjan et al. 2025).

Genetic modification in plants is predominantly carried out by what is historically called *Agrobacterium*-mediated transformation (AMT). The workhorse of this transformation process is a soil-borne pathogen classically known as *Agrobacterium tumefaciens* (hereafter ‘agrobacteria’ is used, following Weisberg et al. (2020), due to revised taxonomy of these bacteria within the broader Rhizobiaceae). Each pathogenic agrobacterial strain contains a virulence plasmid capable of delivering transfer DNA (T-DNA) into plant cells where it can be incorporated into the host’s genome (Larebeke et al. 1974; Nester 2015). To initiate pathogenesis, agrobacteria sense plant-derived phenolic compounds, such as acetosyringone (AS), that are released upon wounding and recognized by the VirA/VirG two-component sensory signal transduction genetic regulatory system. This leads to induction of the virulence machinery required for T-DNA transfer (Jin et al. 1990; Charles et al. 1992; Lee et al. 1995), and induced expression of the many genes involved in T-DNA transfer varies widely among strains (Haryono et al. 2019; Wu et al. 2025). Agrobacteria then transmit T-DNA from the virulence plasmid and effector proteins into plant cells via the VirB/VirD4 type IV secretion system (T4SS) (Li and Christie 2018). The T-DNA contains oncogenes responsible for plant hormone biosynthesis and specialized opine production (Koncz et al. 1983; Gelvin 2000). Successful integration of T-DNA into the host genome can result in sustained expression of oncogenes, causing either crown gall or hairy root disease, and establishing a niche for the bacteria to live on the host (Zhu et al. 2000; Kohli et al. 2003; Dessaux and Faure 2018). The structure of T-DNA genes shows diversity among wild strains and attendant variation in disease phenotype (Gelvin 1990; Brasileiro et al. 1991; Otten 2021).

Following the discovery of the molecular mechanism for agrobacteria pathogenesis, a handful of laboratory strains were developed to transform plants without causing disease. This required deletion of the native T-DNA genes from the virulence plasmid of wild-type isolates (*i.e.*, disarmament) (Ooms et al. 1982; Koncz and Schell 1986; Hood et al. 1986; Lazo et al. 1991; Hood et al. 1993). The most frequently used laboratory strains represent only two species and three distinct plasmid types (De Saeger et al. 2021). These disarmed strains, including derivatives that have had their virulence enhanced by several means, have provided the foundation for AMT for several decades (Anand and Jones 2018; Goralogia et al. 2025b). While there are some additional examples of disarmed strain development, adoption of these for routine plant transformation has thus far been limited (Mankin et al. 2007; Palanichelvam et al. 2000; Lopez-Agudelo et al. 2026). Additionally, several related species of rhizobia have shown the capability to transform plants when armed with the necessary molecular components for T-DNA transfer, at least under laboratory conditions (Broothaerts et al. 2005; Zuniga-Soto et al. 2015; Cho et al. 2022). However, these modified strains usually display inefficient transformation rates compared to agrobacteria.

Agrobacteria strains vary widely in their virulence on different plant species and genotypes (Stomp et al. 1990; Porter and Flores 1991; Benzle et al. 2015; Desmet et al. 2019; Alabed et al. 2024; Lopez-Agudelo et al. 2026). Considering the extensive documentation of strong strain-by-genotype interactions, we undertook a screen of over 100 wild strains from a sequenced collection at Oregon State University for their ability to transform and promote plant regeneration. Comparative genomic studies of the agrobacteria-rhizobia complex (ARC) have shown high levels of diversity both in chromosomal architecture and plasmid type (Weisberg et al. 2020, 2021, 2023), enabling the selection of phylogenetically diverse strains for study. Our work was motivated by the lack of phenotypic characterization for most of these strains, as well as by new molecular techniques that allow for rapid strain disarmament and modification—enabling effective strains to be rapidly converted into tools for plant transformation (Goralogia et al. 2025b). For most experiments, we chose the model plant genotype 717-1B4 (*Populus tremula* x *P. alba*), which has been extensively used for fundamental studies of plant and tree biology (e.g., Zhou et al. 2023; Google Scholar reported 1,170 publications with the search term “717-1B4,” and only 10 fewer publications when “Populus” was added; searches were conducted on 2 December 2026). For many experiments we also used a second model hybrid *Populus* genotype to generate comparative data (353-53, *P. tremula* x *P. tremuloides;* e.g., Goralogia et al. 2026). A subset of strains was then chosen for testing in the more recalcitrant *Populus trichocarpa* and in a *Eucalyptus* interspecific hybrid. We report on the identification of several promising wild strains on one or more genotypes, and high levels of strain-by-genotype interaction. We also report on strains that promote shoot organogenesis, and those that are most affected by the presence versus absence of pre-induction using AS.

## MATERIALS AND METHODS

### Plant propagation & in vitro culture

Hybrid *Populus* genotypes 717-1B4 (hereafter ‘717,’ female clone) and 353-53 (hereafter ‘353,’ male clone) were propagated in magenta boxes on half strength Murashige & Skoog (MS) basal medium [2% sucrose, 200 mg/L L-glutamine, 250 mg/L 2-(N-morpholino) ethanesulfonic acid (MES), 100 mg/L myo-inositol, 10 mL/L F-vitamin cocktail, and 7 g/L agar at pH 5.6] (Murashige & Skoog, 1962; Han et al., 1997). For hybrid 353, supplemental indole-3-butyric acid (IBA) was added to the medium (0.1 mg/L). Shoot cultures were maintained on this medium and grown at 25 °C on a 16-hour photoperiod. Light was provided by fluorescent tubes (TL70, F25T8/TL735, Philips) with a photon flux density of 45 µmol m^-2^s^-1^. Plants that have been maintained on this medium for 40-50 days *in vitro* were used as an explant source for plant transformation.

Black cottonwood (*Populus trichocarpa*) genotype SKWB-24-2 was propagated on woody plant medium (WPM) [20 ml/L WPM-A (250 mM NH_4_NO_3_, 120 mM Ca(NO_3_)_2_**·**4H_2_O), 20 ml/L WPM-B (285 mM K_2_SO_4_), 5 ml/L WPM-C (130 mM CaCl_2_**·**2H_2_O), 5 ml/L WPM-D (125 mM KH_2_PO_4_, 2 mM H_3_BO_3_, 200 µM Na_2_MoO_4_**·**2H_2_O), 5 ml/L WPM-E (300 mM MgSO_4_**·**7H_2_O, 20 mM MnSO_4_**·**H_2_O, 6 mM ZnSO_4_**·**7H_2_O, 20 µM CuSO_4_**·**5H_2_O), 10 ml/L ferrous sulfate/chelate solution (PhytoTech Labs, Product ID: F318), 5 ml/L WPM-G (593 µM thiamine HCl, 812 µM nicotinic acid, 486 µM pyridoxine HCl, 5 mM glycine), 100 mg/L myo-inositol, 1.3 g/L calcium D-gluconate, 20 g/L sucrose, 3 g/L activated charcoal, 3 g/L agar, and 1 g/L Phytagel (Gelrite) at pH 5.6]. Shoot cultures were maintained on this medium and grown at 25 °C on a 16-hour photoperiod. Light was provided by fluorescent lighting as described above. Plants that have been maintained on media for 40-50 days *in vitro* were used as the explant source for plant transformation.

Interspecific *Eucalyptus* hybrid genotypes 45-1 and SP7 (*Eucalyptus grandis x Eucalyptus urophylla*) were propagated on full-strength MS basal medium supplemented with MS vitamins [20 g/L sucrose, 3 g/L activated charcoal, 3.5 g/L Gelrite, and 2 g/L Phytoblend (Caisson Labs) at pH 5.8]. After autoclaving, filter-sterilized 6-benzylaminopurine (BAP, 0.1 mg/L) and α-naphthaleneacetic acid (NAA, 0.01 mg/L) were added. Shoot cultures were maintained on this medium and grown at 25 °C on a 16-hour photoperiod with light intensity as described above. Plants maintained on this medium for 40-50 days *in vitro* were used as the explant source for plant transformation. Hybrid *Eucalyptus* genotype 45-1 was chosen as an alternate woody species due to its high performance in transformation pipelines compared to other hybrid *Eucalyptus* genotypes (Ma et al. 2026).

### Construct Assembly

Assembly of plant transformation binary vectors was done using an established cloning toolkit (Čermák et al. 2017). Modular golden gate cloning was used to assemble binary vectors for plant transformation. Input module plasmids used a ColE1 origin for high copy number in *Escherichia coli* containing ampicillin resistance. Conventional restriction-ligation cloning for each of these base plasmids was used to assemble promoter, gene, and terminator sequences for a total of two base plasmids. Then, golden gate level two assembly was performed via *PaqCI* sites to assemble the selectable markers and reporter genes from each module into a complete binary vector containing agrobacterial T-DNA border sequences. The final assembled binary contained a VS1 origin for high-copy, stable replication in agrobacteria and harbored a kanamycin bacterial selectable marker (Heeb et al. 2000).

### Agrobacteria Selection

Strains of wild agrobacteria were acquired from an established strain collection housed at Oregon State University (Weisberg et al. 2020). The strains used in this study were selected to maximize the diversity of wild bacteria in the screen based on phylogenetic classes of plasmid type, chromosomal background, and combinations thereof using published genomic information (Weisberg et al. 2020, 2021).

### Agrobacteria Transformation

Biovar 1 and 2 agrobacteria strains were transformed using a modified electroporation protocol (Tu et al. 2016). Agrobacteria were grown for 48 hours in liquid mannitol glutamate yeast (MGY) medium [10 g/L mannitol, 2 g/L L-glutamic acid, 0.5g/L KH_2_PO_4_, 0.2 g/L NaCl, 0.2 g/L MgSO_4_·7H_2_O, 1 g/L yeast extract] on an orbital shaker at 28 °C and 200 RPM. One ml of inoculum was spun-down in a tabletop centrifuge at 19,000 x g. Supernatant was removed and the pellet was resuspended in sterile water. Spin down and wash steps were repeated for a total of 3 times before a final resuspension of the pellet in 100 µl sterile water. Fifty µl of washed agrobacteria cells was transferred to a new 1.5 ml Eppendorf microcentrifuge tube containing 1 µl of purified binary vector. Agrobacteria and the plasmid were mixed before transfer to a BTX electroporation cuvette (part no. 45-0124; model no. 610), shocked in a BTX TransPorator Plus (model no. BT720) electroporation unit at 1.85 kV and rescued immediately in 900 µl of liquid MGY medium. Agrobacteria were then allowed to recover on an orbital shaker at 28 °C and 200 RPM for 80 minutes before being plated on solid MGY medium with 15 g/L bacteriological agar and 50 mg/L kanamycin, and subsequently grown in a stationary 28 °C incubator for 48 hours. Single colonies were isolated from the plates and transferred to liquid MGY medium containing kanamycin at appropriate concentration (Table S7) on an orbital shaker at 28 °C and 200 RPM for 48 hours. One ml of inoculum was spun-down and washed in sterile water to be used as a template in colony PCR to confirm binary vector retention. The primers used to check for presence of the binary vector were: 5’-CAGCTTGTCTGTAAGCGGAT-3’ and 5’-GGGAAACGCCTGGTATCTTTATA-3’. Agrobacteria confirmed to have retained the plasmid were stored in a glycerol stock by mixing 900 µl of saturated liquid culture with 900 µl of sterile 50% glycerol in a 1.8 ml screw cap cryovial and stored at −80 °C.

Wild strains that were not suitable for electroporation, namely those in the Biovar 3 group (*Allorhizobium vitis*, classically known as *Agrobacterium vitis*), were transformed with the binary vector using a triparental mating protocol with a helper *E. coli* strain carrying pRK2013 (Wise et al. 2006; Hall et al. 2023). Once colonies developed, they were grown in liquid MG minimal medium (lacking yeast extract) containing kanamycin for two days in a 28 °C shaking incubator. One ml of saturated liquid culture was spun-down and washed in sterile water to be used as a template in colony PCR as described above. Agrobacteria PCR-confirmed to retain the binary vector were saved in a glycerol stock as described above.

### Plant transformation

Stem internodes cut to 4 mm in length were used as the explant source for transformation in all *Populus* species tested. Whole leaf tissue wounded five times along the middle vein with a scalpel was used as the explant source for *Eucalyptus* transformation. Agrobacteria carrying a binary vector were grown from glycerol stock in 50 ml of liquid MGY media containing kanamycin at appropriate concentrations (Table S7) on an orbital 28 °C shaker at 200 RPM for 48 hours (Gordon et al. 2024). Cells were pelleted by centrifugation at 4000 RPM (1992 RCF) for 30 minutes and resuspended in MS-induction medium (MS-IM) [0.5x MS salts, 0.18% D(+) galactose, 200 mg/L L-glutamine, 250 mg/L MES, 100 mg/L myo-inositol, 10 ml/L F-vitamin cocktail]. For the AS versus no AS experiment (Table S1), the co-cultivation medium above was also supplemented with 100 mg/L acetosyringone for the AS treatment. Agrobacteria in MS-IM medium were diluted to OD_600_ of 0.6 and incubated for 1 hour on a 60 RPM shaking platform at room temperature. For the mixed strain co-transformation experiment (Table S1), agrobacteria in MS-IM were incubated for 2 hours under the same conditions. Explant sources as described above were co-cultivated with 50 ml agrobacteria in MS-IM for 40 minutes on a 60 RPM shaking platform before being transferred to hormone-free callus induction media (CIM0) [1x MS salts, 1.28 m*M* MES, pH 5.8, 0.3% Phytoagar, 0.2% Phytagel] for co-culture. Explants were co-cultured with agrobacteria on solid CIM0 medium in the dark at 25 °C for 48 hours.

Following co-cultivation, explants were washed four times in 50 ml sterile water and incubated in 50 ml sterile water supplemented with 400 mg/L timentin, 400 mg/L cefotaxime, 50 mg/L carbenicillin, and 25 mg/L rifampicin on a 60 RPM shaking platform for 1 hour to eliminate remaining agrobacteria. After washing, explants were blotted on sterilized paper towels, and 12 explants each were plated on hormone-free CIM0H1TCCR [1x MS salts, 1.28 m*M* MES, 100 mg/L myo-inositol, 30 g/L sucrose, 0.3% Phytoagar, 0.2% Phytagel, 200 mg/L timentin, 200 mg/L cefotaxime, 100 mg/L carbenicillin, and 50 mg/L rifampicin at pH 5.8] with antibiotics included to restrict wild agrobacteria growth. This medium also contained low amounts of hygromycin (1 mg/L) to select for transgenic cells while not completely suppressing growth of non-transgenic tissue. Plates were kept in the dark at 21 °C for 3 weeks before being transferred to growth chambers set to 25 °C and a 16-hour photoperiod with a photon flux density of 40-60 µmol m^-2^s^-1^. Explants were subcultured onto the same medium every 3 weeks.

For mixed strain co-transformation experiment in 717 (Table S1), the wild agrobacteria strain or S82 control containing a GFP reporter gene and laboratory strain containing a DsRed reporter gene were each normalized to OD_600_ = 0.6 and subsequently mixed at a 1:1 ratio before treating explants as described above. Explants were washed five times in sterile water following co-cultivation and blotted on sterilized paper towels. Twelve explants were placed on the surface of hormone-free CIM0S5TCCR [1x MS salts, 1.28 m*M* MES, pH 5.8, 0.3% Phytoagar, 0.2% Phytagel, 5 mg/L spectinomycin, 200 mg/L timentin, 200 mg/L cefotaxime, 100 mg/L carbenicillin, and 50 mg/L rifampicin] in 100 mm petri dishes. Plates were kept in the dark at 21 °C for 3 weeks before being subcultured and transferred to growth chambers with parameters described above. At the 3-week timepoint, explants were subcultured onto CIM0S30TCCR containing 30 mg/L spectinomycin in addition to the media components listed above to increase selection pressure for cells transformed with the T-DNA from the disarmed laboratory strain. After 7 weeks, the explants were transferred onto new plates containing the same hormone-free CIM0S30TCCR medium.

### Phenomic imaging and data collection

Plates containing *Populus* explants were imaged 10 weeks post-inoculation and in *Eucalyptus* explants 8 weeks post-inoculation using a MacroPhor Array™ imager from Middleton Spectral Vision. The MacroPhor Array imager recorded RGB images using a Canon EOS Rebel T6i DSLR camera and fluorescent hyperspectral images using an Andor Zyla sCMOS hyperspectral camera and a 488nm laser (Z-Laser, part no. 101052110).

Images were processed using an in-house bioinformatics pipeline to perform semantic segmentation of RGB images and overlay tissue data over fluorescent data. The model for performing semantic segmentation is Google’s DeepLabv3 trained on diverse *Populus* species and genotypes using manually annotated data. The model has been used in genome wide association studies (GWAS) in black cottonwood as a reliable source of phenotypic data (Nagle et al. 2024).

### Statistical Analyses

For comparisons of wild strains to the C58 control in the second in-depth 717 screen (Table S1), multiple independent generalized linear mixed-effects models (GLMMs) were built for the responses of interest including the experimental day as a random effect and strain identity as a fixed effect. Mixed-effect GLMMs were checked for model fit using the R package ‘DHARMa’ (Hartig et al. 2026). For the rate of GFP callus formation, a beta-binomial GLMM was fit using the R package ‘glmmTMB’, with plate-level binomial totals modeled using explant count as observation weights (Brooks et al. 2017). For total shoot area, a beta regression GLMM was fit using the R package ‘glmmTMB’ (Brooks et al. 2017). For the beta regression model, proportions bounded at 0 and 1 were adjusted using the Smithson-Verkuilen squeeze prior to model fitting (Smithson and Verkuilen 2006). No GLMM was constructed for GFP shoot area due to poor model fit and highly skewed data distribution. Strain effects were summarized using estimated marginal means (EMMs) in the R package ‘emmeans’ (Lenth et al. 2026). Each wild strain with a non-zero response was compared to the C58 standard using Dunnett-adjusted contrasts to evaluate the magnitude of differences and significance level (Dunnett 1955). Results are reported as odds ratios (*OR*) relative to C58, with asymptotic Wald’s *z*-statistics and Dunnett-adjusted *p*-values. Statistical significance was assessed at α = 0.05.

To analyze the effects of wild strain plasmid and chromosomal background in the second screen in 717, separate nested linear mixed-effects models were fit via restricted maximum likelihood (REML) for plate-level transformation efficiency and total shoot area using the R package ‘lme4’ (Bates et al. 2015). Virulence plasmid and chromosome types were included as additive fixed effects, while strain identity and experimental day were included as random intercepts to account for nesting of plates within strains and experimental variation. Type II F-tests with finite Kenward-Roger denominator degrees of freedom were computed by comparing the full REML model against reduced models dropping each fixed factor using the R package ‘pbkrtest’ (Halekoh and Højsgaard 2014), with partial eta-squared (ηₚ²) derived from the Kenward-Roger F-statistics and degrees of freedom. To partition total variance into additive components summing to 100%, marginal and conditional R^2^ values were computed following Nakagawa and Schielzeth (2013), and the unique percentage of total variance attributed to plasmid or chromosome was estimated as semi-partial R^2^ (R^2^*_m,full_* – R^2^*_m,reduced_*; Stoffel et al. 2021), with the remaining fixed-effect variance attributed to shared plasmid and chromosome variance alongside strain, experimental day, and residual variance components.

To further investigate the influence of strain phylogeny and reduce the dimensionality of phenotypic responses, a principal component analysis (PCA) was constructed on plate-level log(x+1)-transformed responses: transformation efficiency (proportion of explants with GFP callus), total shoot area, GFP shoot area, total callus area, and GFP callus area. Responses were mean-centered and scaled to unit variance.

For comparisons of wild strains in hybrid 353, *P. trichocarpa* genotype SKWB-24-2, and *Eucalyptus* hybrid genotype 45-1 (Table S1), we used Kruskal-Wallis rank-sum tests on each genotype with transformation efficiency (proportion of explants with GFP callus) as the response variable and strain as the predictor variable (Kruskal and Wallis 1952). No pairwise tests were performed due to low statistical power as a result of our small sample sizes.

Quantitative analysis for AS versus no AS in 717 and 353 (Table S1) used a three-way type III aligned rank transform (ART)-ANOVA to determine the main effects and interactions using the ARTool R package (Wobbrock et al. 2011; Kay et al. 2025). ART-ANOVA was used because the data violated assumptions of normality and homoscedasticity. Strains present in all four genotype by AS condition combinations, that were non-zero for at least one genotype by AS condition, were included in the model. The transformation efficiency (percent of explants with GFP callus) response was modeled using strain identity, tree genotype, and AS condition as fixed factors, including all two-way and three-way interactions.

For comparisons of wild strains to the S82 control in the mixed strain co-transformation experiment (Table S1), plate-level GFP callus and DsRed shoot area proportions were compared among strains using the Kruskal-Wallis rank-sum test. When the omnibus test was significant (*p* < 0.05), pairwise differences versus the S82 control were evaluated with Dunn’s test (Dunn 1964). The *p*-values were adjusted for multiple hypothesis testing using the Holm method (Holm 1979).

## RESULTS

### Transformation and regeneration varied widely across agrobacteria genomic classifications

To evaluate how natural diversity of agrobacteria influenced plant TR dynamics, we screened a phylogenetically diverse set of agrobacteria species for their ability to transform and induce regeneration in multiple woody plant species. The agrobacteria strains selected represent a diversity of chromosomal backgrounds and Ti/Ri plasmid types that are present across the species complex. Two independent screens were carried out in the hybrid *Populus* genotype 717. In the initial screen, we tested 104 strains on genotype 717. This first screen revealed a high degree of variation in transformation efficiency 10 weeks post-infection (Fig. 2). The greatest average transformation rate was observed from strains harboring Ti Ia, Ti Ib, or Ri III virulence plasmids (Fig. 2, S1). While distinct individual strains containing rarer virulence plasmid configurations (Ti Ic and Ti Ia plus Ri II) displayed greater rates of transgenic callus development, they were represented by low replication due to their unique occurrence in the collection (Fig. S1). At the species-level, average transformation efficiency from the initial screen showed the greatest response in *Agrobacterium fabrum*, *Rhizobium rhizogenes*, and *Agrobacterium tumefaciens* chromosomal backgrounds (Fig. 2, S1).

**Figure 1.**
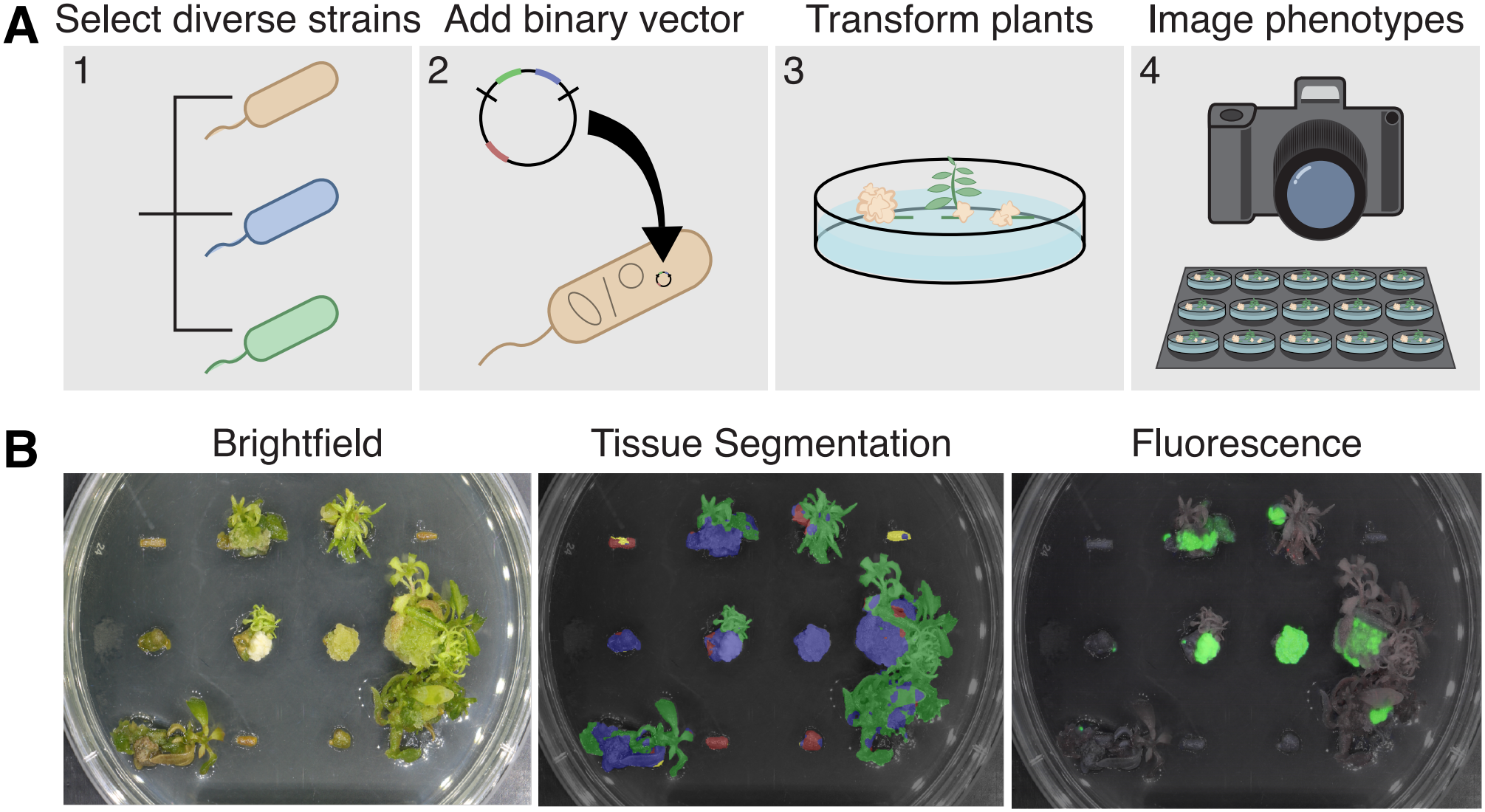
Workflow of wild agrobacteria screen in woody species. **A)** Overview of screening methods: selecting phylogenetically diverse strains with virulence plasmid, insertion of binary vector for transferring a plant reporter gene (GFP) and selectable marker (hygromycin resistance), transformation of plant species, and phenotypic imaging using a Middleton Spectral Vision macroPhorTM Array. **B)** Plate example of hybrid 717-1B4 (*Populus tremula* x *Populus alba*, female clone) transformed using strain C58 after analyzing image data through a custom in-house bioinformatics pipeline https://github.com/BigPhenomics. Tissue segmentation shows background (black), stem explant (red), callus (blue), shoot (green), and contamination or necrosis (yellow) tissue types. Fluorescence false color image shows GFP fluorescent pixels and intensity in green. Images taken 10 weeks after transformation.

**Figure 2.**
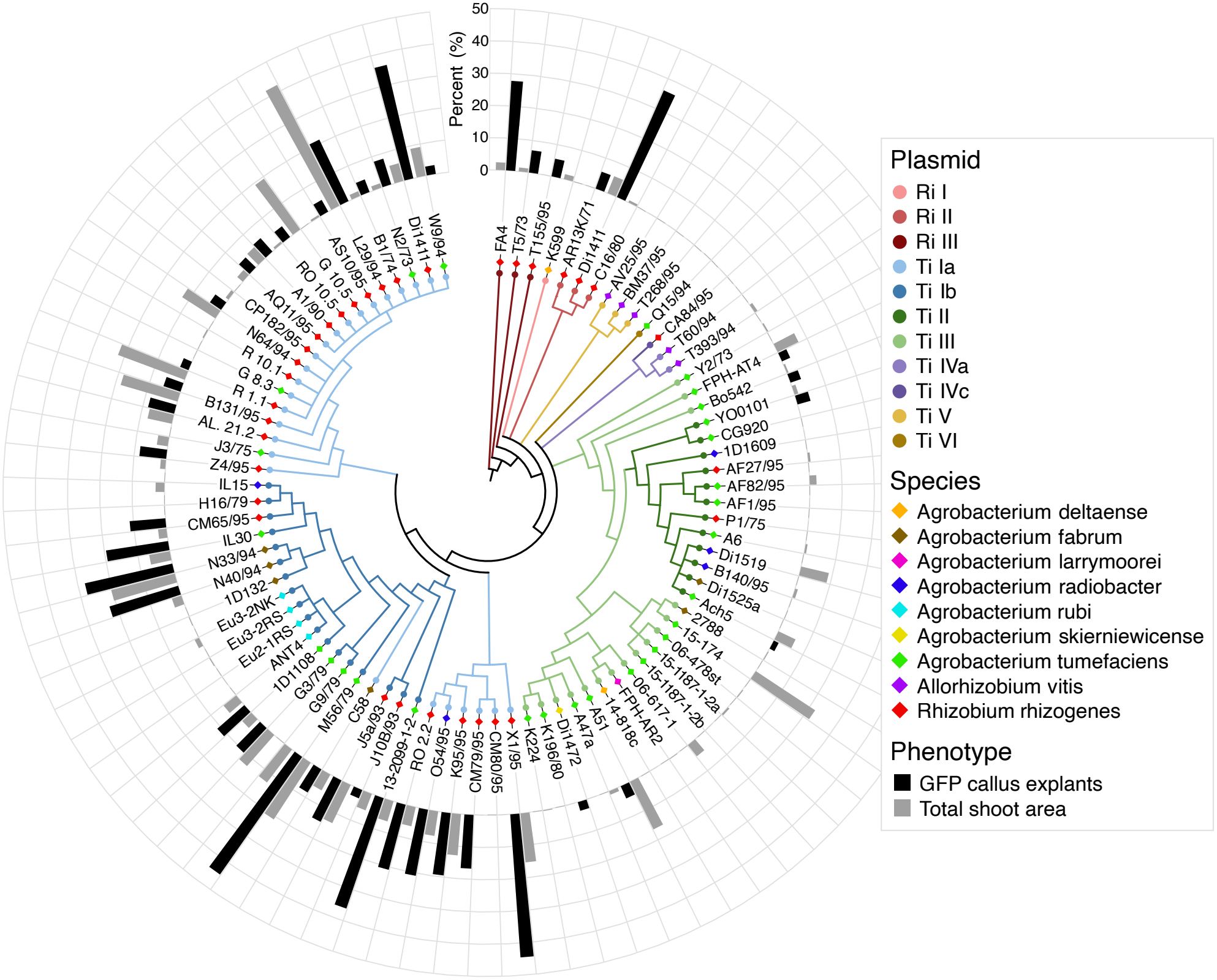
Plasmid and chromosome type diversity of 85 strains and plant transformation responses in 717-1B4 (Populus tremula x Populus alba, female clone) first screen. Cladogram representing plasmid type diversity, specific isolate bacterial species, and average transformation efficiency and total shoot regeneration responses of plants 10 weeks after transformation. Tree topology adapted from Weisberg et al. (2020) pruned to display strains tested in this study. Median replicate count of 3 plates per strain.

To validate these initial observations, a subset of the strains that produced high and low transformation rates were repeated under increased replication in a second screen of 717 (Table S1). C58, the progenitor of most commonly used lab strains, was included in each experimental batch to account for experiment-to-experiment variation. Trends from the second screen were consistent with the first, with 84.6% of poorly-performing strains (transformation rate < 7.5% in first screen) and 94.1% of the more effective strains (transformation rate > 7.5% in first screen) maintaining their same classification in the second screen (Fig. S2). The top 5 strains for transformation efficiency, total shoot development, and GFP shoot development all contained a variant of the Ti I virulence plasmid (Ti Ia, Ti Ib, or Ti Ic) (Fig. 3A, 3B, 3C).

**Figure 3.**
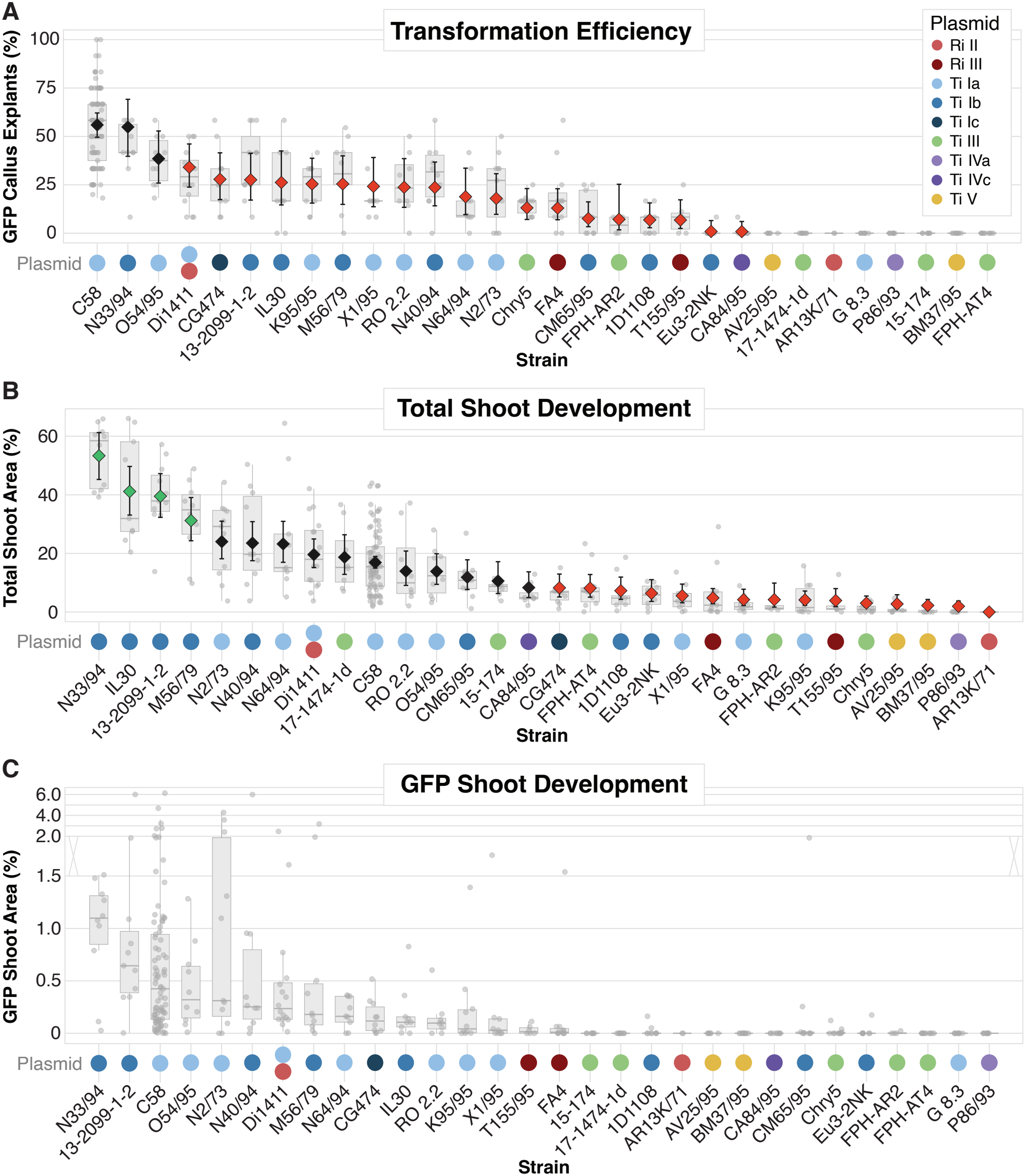
In-depth screen of 717-1B4 (*Populus tremula* x *Populus alba*, female clone) for transformation efficiency and regeneration response using 30 wild agrobacteria strains. Light gray points are plate-level observations; gray boxes show raw data distribution. Diamonds and error bars indicate estimated marginal means (EMMs) ± 95% confidence intervals from generalized linear mixed-effects models (GLMMs) fitted as described in the methods section. Panels A and B display multiple pairwise comparisons of strain versus C58 standard using Dunnett-adjusted contrasts from the same models. Black diamonds indicate no significantly different response (*p* > 0.05), green diamonds indicate significantly greater response (*p* < 0.05, positive z-ratio), and red diamonds indicate significantly less response (*p* < 0.05, negative z-ratio). Median replicate count of 9 plates per strain. Data collected 10 weeks after transformation. **A)** Transformation efficiency measured by the proportion of explants containing GFP callus. Strains with a zero mean response were excluded from contrasts. **B)** Total shoot development measured by the proportion of plate area containing both non-transgenic and GFP shoots. **C)** GFP shoot development measured by the proportion of plate area containing GFP shoots. Y-axis and scale split to display outlier replicates.

To map the multivariate influence of strain phylogenetics further, a principal component analysis (PCA) was performed using plate-level log(x+1)-transformed transformation efficiency, area of transgenic callus, area of total callus, area of transgenic shoot, and area of total shoot (Fig. 4). Principal component (PC) 1 explained 73.2% of variance and PC2 explained 15.7%. The pairwise projection of PC1 versus PC2 showed distinct grouping density of virulence plasmid types Ti Ia, Ti Ib, Ti Ic, and Ti Ia plus Ri II clustered along the negative PC1 space, while Ri III density appeared more central (Fig. 4A). This comparison also showed *A. fabrum*, *A. tumefaciens*, *R. rhizogenes*, and *Agrobacterium radiobacter* showing density greatly grouped towards the negative PC1 space, and both *A. tumefaciens* and *Allorhizobium vitis* showed density groupings split on either ends of the PC1 space (Fig. 4B).

**Figure 4.**
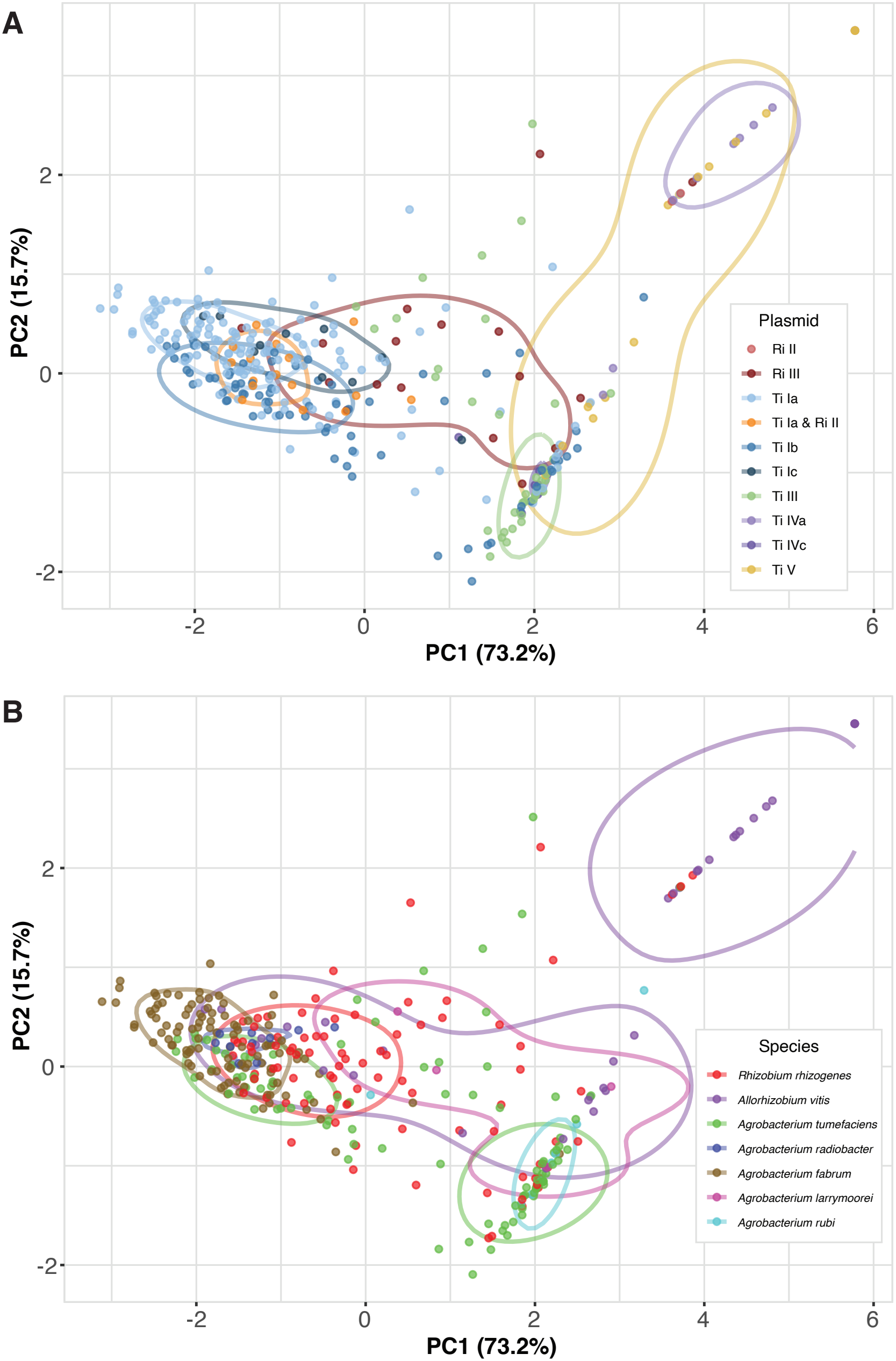
Principal component analysis (PCA) of transformation efficiency and regeneration phenotypes in second in-depth screen of hybrid 717 (*Populus tremula* x *Populus alba*, female clone). PCA was conducted on plate-level data using five log(x+1)-transformed response variables: transformation efficiency (percentage of GFP callus explants), GFP callus pixels, GFP shoot pixels, total callus pixels, and total shoot pixels. All variables were mean-centered and scaled to unit variance before analysis. Axis labels report the proportion of total variance explained by each component (PC1, 73.2% and PC2, 15.7%). Translucent contours indicate regions of elevated point density for each group, estimated by two-dimensional kernel density and drawn at 50% of the group-specific peak density; contours are shown only for groups with at least four replicates. Each point is one biological replicate (n = 342). **A)** Pairwise principal component (PC) score plots of PC1 vs. PC2 colored based on strain plasmid type. **B)** Pairwise principal component (PC) score plots of PC1 vs. PC2 colored based on strain chromosomal identity.

### Some wild strains enhanced shoot regeneration but did not increase transformation efficiency

The second screen in 717, with its expanded Petri dish numbers and use of a standard strain (C58) in all experiments, allowed for more rigorous, statistically-powered comparisons to be made between wild agrobacteria strains. Estimated marginal means (EMMs) derived from generalized linear mixed-effects models (GLMMs) were utilized to account for day-to-day experimental variation, with C58 included as a treatment in each experimental day. Independent models were built, as described in the methods, for the responses of transformation efficiency and total shoot development.

For transformation efficiency, the greatest estimated transformation rate was from C58 at 55.95% of explants containing GFP callus (Table S2). Two non-zero strains showed no significant difference to C58: N33/94 (54.87%) and O54/95 (38.49%). Relative to C58, all other wild strains with a non-zero response exhibited significantly lower estimated transformation efficiencies (Dunnett-adjusted *p* < 0.05, Fig. 3A, Table S3). No wild strains showed a significant increase in transformation efficiency compared to C58 (Fig. 3A, Table S3).

Total shoot area showed a more mixed pattern, four strains significantly outperformed C58 in estimated shoot area: N33/94 (*OR* = 5.58, 95% CI [3.22, 9.65], *p* = 6.36 × 10^-14^), IL30 (*OR* = 3.41, 95% CI [1.92, 6.09], *p* = 2.89 × 10^-9^), 13-2099-1-2 (*OR* = 3.19, 95% CI [1.87, 5.45], *p* = 9.89 × 10^-10^), and M56/79 (*OR* = 2.22, 95% CI [1.25, 3.95], *p* = 6.80 × 10^-4^) (Fig. 3B, Table S3). Conversely, fifteen strains showed a significant reduction in estimated total shoot area compared to C58, while 10 strains exhibited no significant difference (Fig. 3B, Table S3).

Transgenic shoot area metrics were underpowered to perform similar GLMM analyses. There were examples of transgenic shoots expressing GFP from wild strains, like N33/94, in the absence of exogenous growth hormones in culture media (Fig. 5A). While there was an impact of strain identity on the instances of GFP shoot formation, these results remain descriptive (Fig. 3C). Wild strain N33/94 showed the greatest median area of GFP shoot area, followed by 13-2099-1-2 and C58 (Fig. 3C).

**Figure 5.**
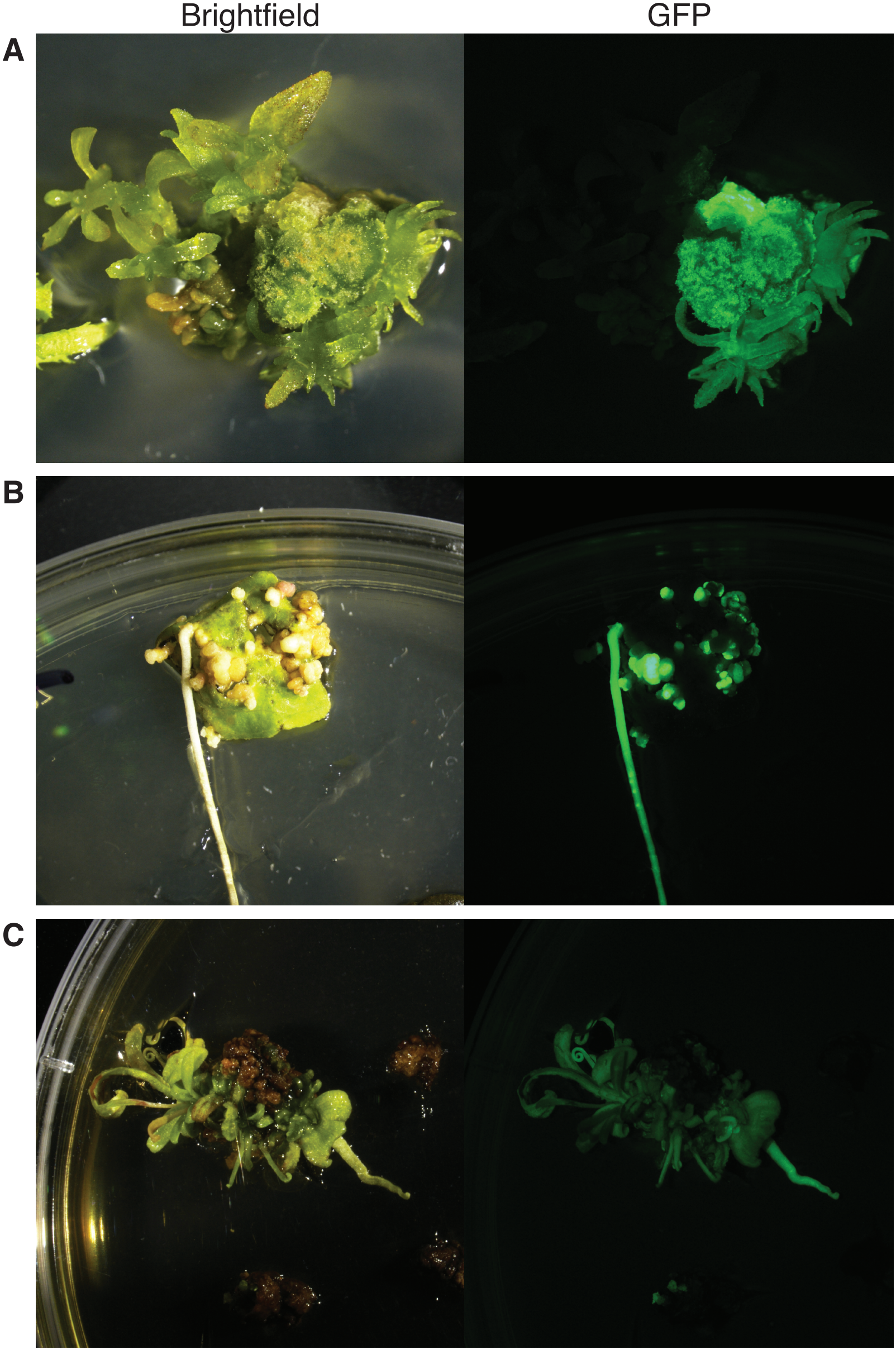
Microscope images of transformed explants in multiple species using wild agrobacteria strains. Panel A imaged 10 weeks after transformation, panel B 8 weeks after transformation, and panel C 11 months after transformation. **A)** Transformant in hybrid 717-1B4 (*Populus tremula* x *Populus alba*, female clone) showing GFP positive shoots using strain N33/94. **B)** Transformant in hybrid *Eucalyptus* genotype 45-1 (*Eucalyptus grandis* x *Eucalyptus urophylla*) showing GFP positive callus and root using strain Di1411. **C)** Transformant in hybrid *Eucalyptus* genotype SP7 (*Eucalyptus grandis* x *Eucalyptus urophylla*) showing GFP positive shoots using strain 13-2099-1-2.

To further investigate the influence of strain phylogenies on observed phenotypes in the second 717 screen, separate nested linear mixed-effects type II ANOVAs were performed on transformation efficiency and total shoot area responses with plasmid and chromosome as fixed effects and strain identity and experimental day as random effects. For transformation efficiency response, the effect of the chromosome term was found to be significant and accounted for 28.71% of total variance (*F*(5, 14.24) = 4.21, *p* = 0.01, ηₚ² = 0.60, Table 1). The effect of the plasmid term for the transformation efficiency response accounted for 11.77% of total variance but was non-significant at the 0.05 level (*F*(8, 14.95) = 2.33, *p* = 0.08, ηₚ² = 0.56, Table 1). Neither of the main fixed effects were found to be significant for total shoot area response at the 0.05 level; the plasmid effect accounted for 2.04% of total variance (*F*(8, 14.99) = 2.39, *p* = 0.07, ηₚ² = 0.56) and the chromosome effect 10.21% of total variance (*F*(5, 14.29) = 2.48, *p* = 0.08, ηₚ² = 0.47; Table 1).

**Table 1.** Results of nested linear mixed-effects type II ANOVA evaluating transformation efficiency and total shoot area responses in the second screen of 717-1B4 (‘717’, *Populus tremula* x *Populus alba*, female clone). Virulence plasmid and chromosomal type were modeled as additive fixed effects with strain identity and experimental day as random intercepts. Fixed-effect significance and percent total variance partitions were calculated as described in the methods.

| Response | Term | Numerator Degrees of Freedom | Denominator Degrees of Freedom | *F*-value | *p*-value | Partial Eta-Squared (η<sub>p</sub><sup>2</sup>) | Total Variance (%) | Marginal *R*<sup>2</sup><sub>m</sub> | Conditional *R*<sup>2</sup><sub>C</sub> |
|---|---|---|---|---|---|---|---|---|---|
| Proportion of GFP Callus Explants | Plasmid | 8 | 14.9519 | 2.3314 | 0.0752 | 0.5550 | 11.7722 | 0.4934 | 0.7477 |
| Proportion of GFP Callus Explants | Chromosome | 5 | 14.2385 | 4.2124 | 0.0148 | 0.5966 | 28.7103 | 0.4934 | 0.7477 |
| Proportion of GFP Callus Explants | Shared Fixed & Random Effects (Strain + Day) | NA | NA | NA | NA | NA | 34.2853 | 0.4934 | 0.7477 |
| Proportion of GFP Callus Explants | Residual | NA | NA | NA | NA | NA | 25.2322 | 0.4934 | 0.7477 |
| Total Shoot Area Proportion | Plasmid | 8 | 14.9922 | 2.3852 | 0.0699 | 0.5600 | 2.0412 | 0.3214 | 0.6721 |
| Total Shoot Area Proportion | Chromosome | 5 | 14.2938 | 2.4843 | 0.0813 | 0.4650 | 10.2090 | 0.3214 | 0.6721 |
| Total Shoot Area Proportion | Shared Fixed & Random Effects (Strain + Day) | NA | NA | NA | NA | NA | 54.9644 | 0.3214 | 0.6721 |
| Total Shoot Area Proportion | Residual | NA | NA | NA | NA | NA | 32.7853 | 0.3214 | 0.6721 |

### Some agrobacteria taxa gave efficient transformation in other Populus and Eucalyptus genotypes

To determine if the phenotypic patterns observed in the 717 hybrid *Populus* model system extended to other challenging tree hosts, wild agrobacteria screens of varying scales were executed across alternate woody species and genotypes. These host targets included an additional hybrid *Populus* 353-53 (‘353’, *Populus tremula* x *Populus tremuloides*, male clone), black cottonwood genotype SKWB-24-2 (*P. trichocarpa*), and hybrid *Eucalyptus* genotype 45-1 (*Eucalyptus grandis* x *Eucalyptus urophylla*) (Table S1). Separate Kruskal-Wallis tests for each genotype identified significant differences in transformation efficiency among strains within each genotype tested, though the sampling depth was too low to make post-hoc comparisons (Table S4).

Overall transformation efficiency for 353 was low. Notably, every strain that produced an average transformation efficiency above 10% contained either a Ti Ia or Ti Ib virulence plasmid (Fig. 6A). Transformation in black cottonwood genotype SKWB-24-2 showed four out of five top strains containing either a Ti Ia or Ti Ib virulence plasmid (Fig. 6B). However, the top performing strain, K224, contained a Ti III virulence plasmid with an average transformation efficiency of 38.9% (Fig. 6B).

**Figure 6.**
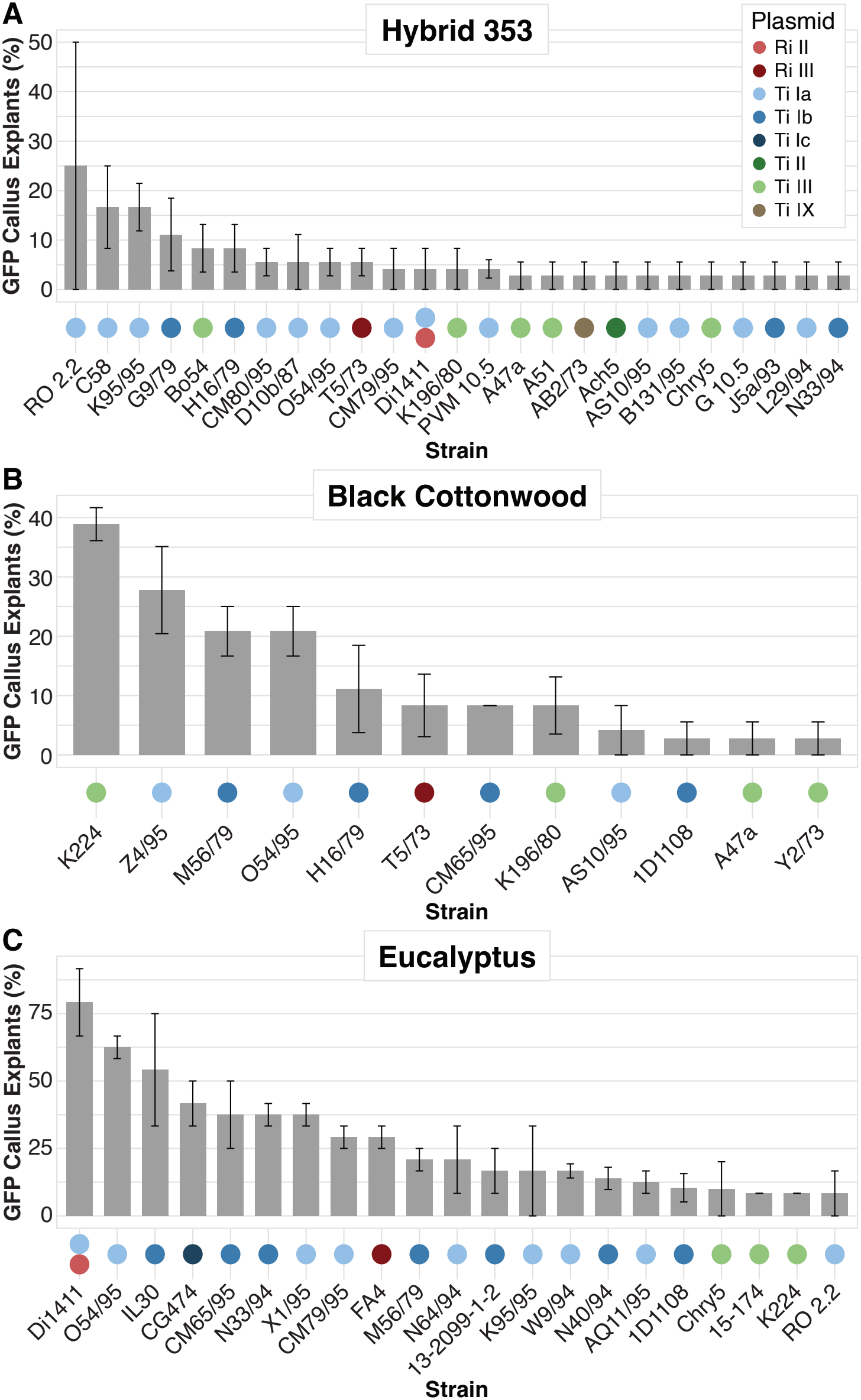
Transformation efficiency of wild strains in various woody species. Transformation efficiency measured by the mean proportion of explants containing GFP callus (gray bars) ± standard error (black bars). Data visualization only contains strains with a non-zero transformation response. **A)** Hybrid 353 (‘353-53’, *Populus tremula* x *Populus tremuloides*, male clone) wild strain transformation efficiency, median replicate count of 3 plates per strain. Data collected 10 weeks after transformation. **B)** Black cottonwood (*Populus trichocarpa* genotype SKWB-24-2) wild strain transformation efficiency, median replicate count of 3 plates per strain. Data collected 10 weeks after transformation. **C)** *Eucalyptus* (*Eucalyptus grandis* x *Eucalyptus urophylla* genotype 45-1) wild strain transformation efficiency, median replicate count of 2 plates per strain. Data collected 8 weeks after transformation.

In comparison, transformations within the hybrid *Eucalyptus* genotype 45-1 yielded higher overall transformation efficiencies, and the top 5 strains contained a Ti I virulence plasmid variant (Ti Ia, Ti Ib, or Ti Ic) with the top strain containing both Ti Ia and Ri II virulence plasmids (Fig. 5B, 6C). There was an example of a transgenic shoot in an additional hybrid *Eucalyptus* genotype SP7, appearing 11 months after transformation with wild strain 13-2099-1-2 (Fig. 5C).

### Acetosyringone inducibility, agrobacteria strain, and plant genotype interacted strongly

To determine the extent to which AS impacts transformation efficiency in two different hybrid *Populus* genotypes, 21 strains were tested in both AS and no AS conditions in 717 and 353. Overall transformation efficiencies for 717 were higher than for 353, with observed changes in strain performance based on chemical induction (Fig. 7). A three-way type III ART-ANOVA was performed on 19 non-zero strains tested across all genotype x AS treatment combinations to evaluate the relative effect sizes of wild strain, tree genotype, AS treatment, and their interactions (Table 2). Effect sizes are reported as partial eta-squared (ηₚ²), representing the proportion of remaining variance (effect plus residual variance) explained by each term after controlling for all other terms in the model. Strain identity exhibited the largest effect (ηₚ² = 0.53, *p* = 9.73 × 10^-54^), followed by the tree genotype (ηₚ² = 0.45, *p* = 5.15 × 10^-53^), and the strain x genotype interaction (ηₚ² = 0.31, *p* = 5.26 × 10^-23^, Table 2). Chemical induction by AS displayed a smaller, but significant effect (ηₚ² = 0.15, *p* = 5.90 × 10^-16^), with additional statistically significant contributions from higher-order interactions: strain x AS (ηₚ² = 0.22, *p* = 8.50 × 10^-14^), strain x genotype x AS (ηₚ² = 0.19, *p* = 1.01 × 10^-10^), and genotype x AS (ηₚ² = 0.04, *p* = 3.69 × 10^-5^, Table 2).

**Figure 7.**
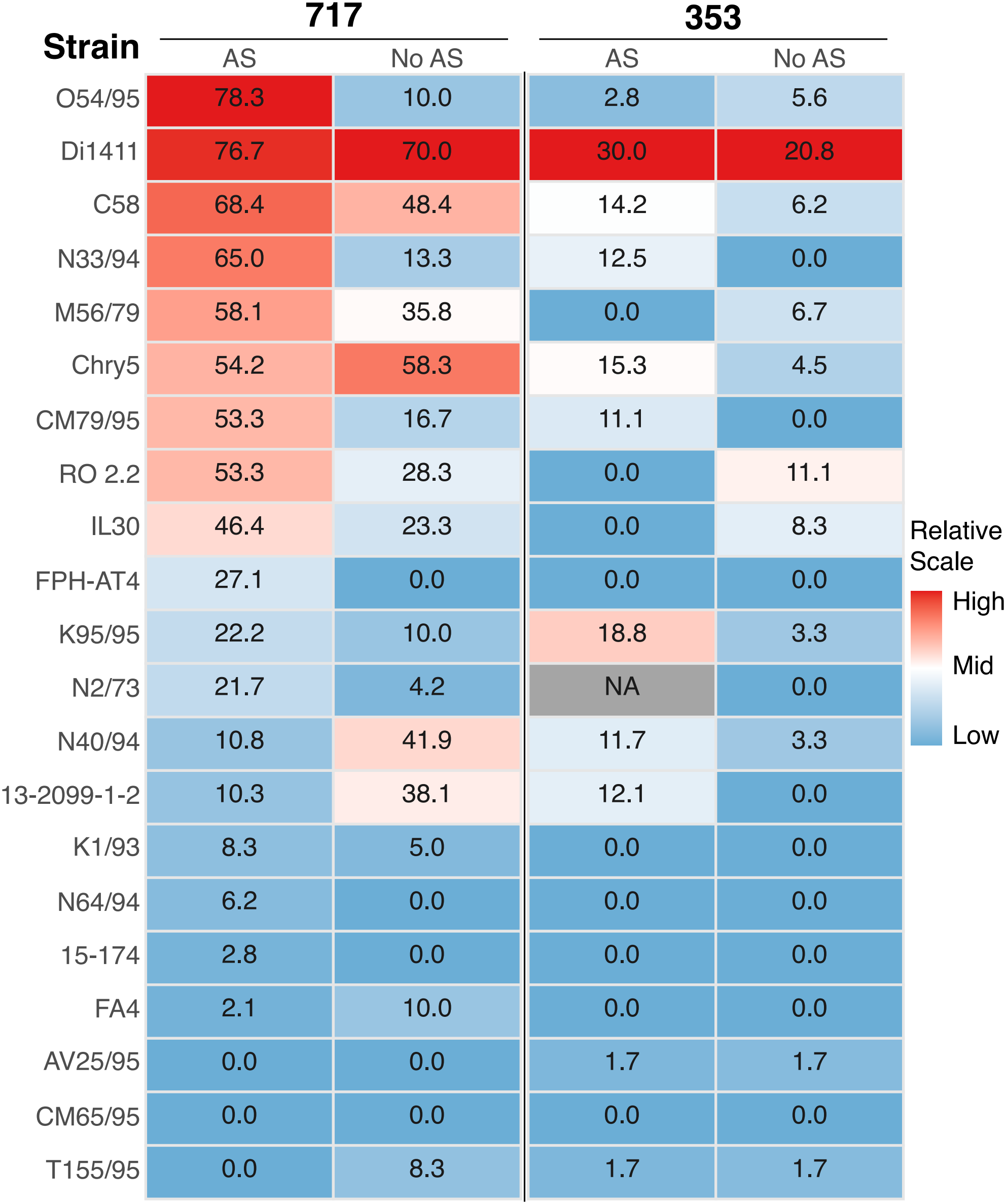
Transformation efficiency of strains with and without acetosyringone (AS) in 717-1B4 (717, *Populus tremula* x *Populus alba*, female clone) and 353-53 (353, *Populus tremula* x *Populus tremuloides*, male clone). Transformation efficiency measured as the mean percentage of explants containing GFP callus. Color scale is relative to the minimum and maximum of each column. Data collected 10 weeks after transformation. Median replicate number of 5 plates per strain and AS treatment condition.

**Table 2.** Results of three-way type III ART-ANOVA evaluating transformation efficiency in 717-1B4 (’717’, Populus tremula x Populus alba, female clone) and 353-53 (’353’, *Populus tremula* x *Populus tremuloides*, male clone) in the AS vs. no AS experiment using strain identity, tree genotype, AS condition, and all interactions as effects.

| Term | Degrees of Freedom | Degrees of Freedom Residual | Sum of Squares | Sum of Squares Residual | *F*-value | *p*-value | Partial Eta-Squared (η<sub>p</sub><sup>2</sup>) |
|---|---|---|---|---|---|---|---|
| Strain | 18 | 399 | 4413346.4568 | 3978431.2731 | 24.5899 | 9.73E-54 | 0.5259 |
| Genotype | 1 | 399 | 2875798.9223 | 3582013.7396 | 320.3348 | 5.15E-53 | 0.4453 |
| AS | 1 | 399 | 1240736.4735 | 6948922.3125 | 71.2418 | 5.90E-16 | 0.1515 |
| Strain x Genotype | 18 | 399 | 2589931.4510 | 5771474.6075 | 9.9472 | 5.26E-23 | 0.3097 |
| Strain x AS | 18 | 399 | 1933113.6506 | 6763621.6187 | 6.3355 | 8.50E-14 | 0.2223 |
| Genotype x AS | 1 | 399 | 355588.3780 | 8146807.0421 | 17.4154 | 3.69E-05 | 0.0418 |
| Strain x Genotype x AS | 18 | 399 | 1649689.9570 | 7075082.2710 | 5.1686 | 1.01E-10 | 0.1891 |

### Co-transformation with selected strains promoted transgenic shoot regeneration

Co-transformation of a disarmed laboratory strain alongside a strain containing certain oncogenic T-DNA genes from agrobacteria is a recognized method for increasing transgenic shoot regeneration (Goralogia et al. 2025a). To investigate whether specific wild strains from our collection could promote transgenic shoot regeneration of 717 in a co-transformation context, wild strains were mixed with the disarmed laboratory strain AGL-1 and used for transformation. The AGL-1 strain delivered a T-DNA containing a DsRed fluorescent reporter gene and spectinomycin plant selection gene, while wild agrobacteria delivered a GFP fluorescent reporter gene via a different binary vector (Fig. S3A, S3B). Following transformation, transgenic DsRed shoot regeneration and GFP callus regeneration were quantified (Fig. 8B, Table S5). A validated S82 oncogene set, cloned out of wild agrobacteria strain 82.139, and an empty (AGL-1 only) control were included for each experimental day.

**Figure 8.**
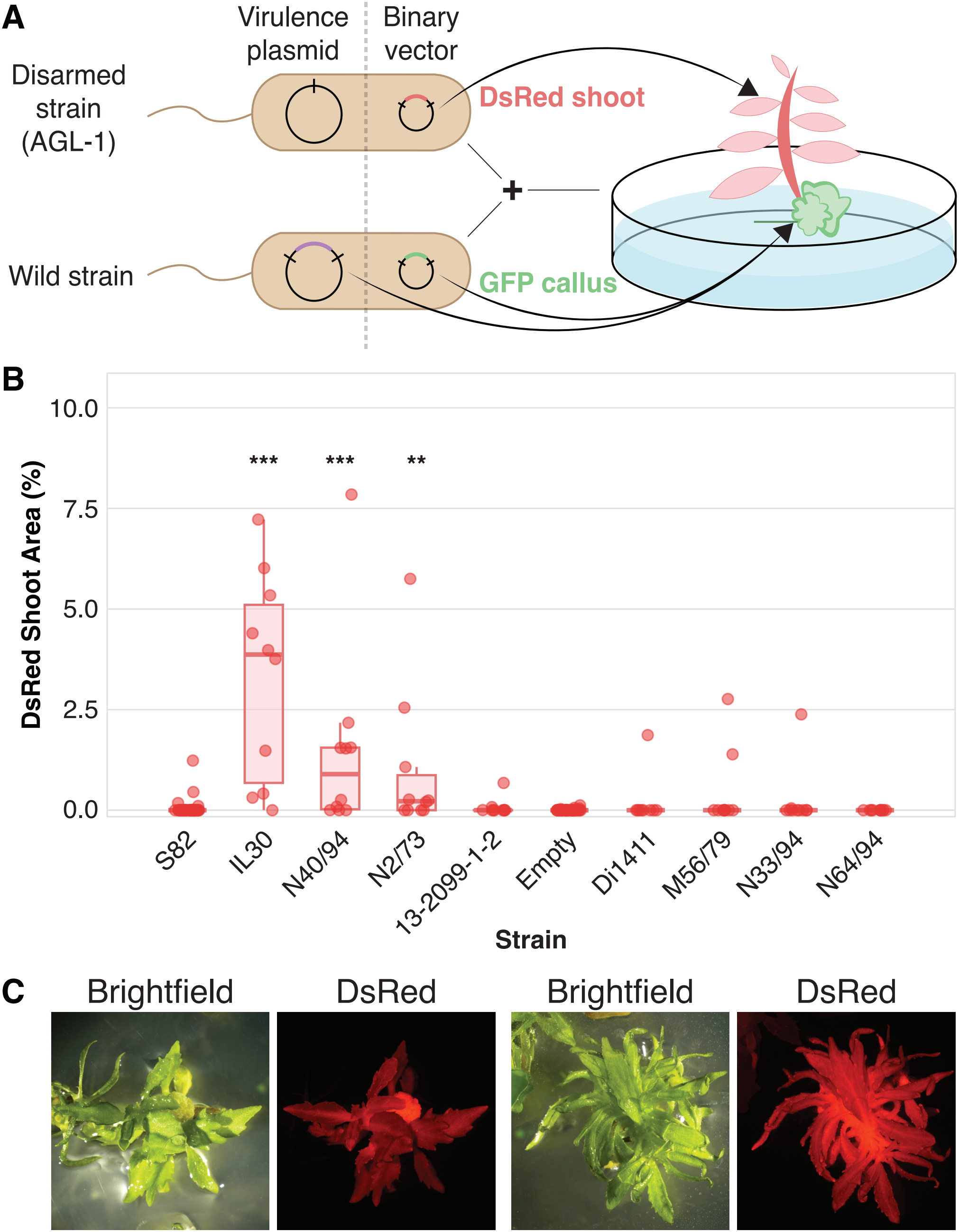
Regeneration phenotypes of 717-1B4 (*Populus tremula* x *Populus alba*, female clone) after co-transformation with wild strain and AGL-1 laboratory strain combination. GFP reporter is launched from wild agrobacteria strain while DsRed reporter is launched from AGL-1 disarmed strain. Empty indicates AGL-1 only control. Red points are plate-level observations; red boxes show raw data distribution. Stars indicate significance level (** p < 0.01, *** p < 0.001) after performing Kruskal-Wallis test and post-hoc Dunn’s test with Holm correction of each strain versus a published S82 standard (Goralogia et al. 2025a). Median replicate count of 10 plates per strain mixture. Data collected 10 weeks after transformation. **A)** Co-transformation methodology and analyzed phenotypes. **B)** DsRed shoot area measured by the proportion of plate area containing DsRed shoots. **C)** Brightfield and fluorescent microscope images of transgenic shoots positive for DsRed reporter gene 10 weeks after transformation with IL30 and AGL-1 co-transformation treatment.

Differences among treatments were tested using the Kruskal-Wallis rank-sum test followed by Dunn’s pairwise test of each wild strain to the S82 control, with the *p*-values corrected using Holm’s adjustment for multiple hypothesis testing. DsRed shoot regeneration was notably low for S82, potentially reflecting the reduced performance in stem internode explants compared to leaf explants, as previously reported (Fig. 8B, Table S5). The results of the Kruskal-Wallis omnibus test showed significance for both GFP callus and DsRed shoot area responses with strain as a predictor (Table S5). Following a significant omnibus test and post-hoc Dunn’s pairwise comparisons, three strains showed a significant increase in DsRed shoot area compared to the S82 control: IL30 (*p* = 4.88 × 10^-9^), N40/94 (*p* = 6.80 × 10^-5^), and N2/73 (*p* = 0.0019) (Fig. 8B, Table S6). Only one strain, IL30, showed a significant increase in GFP callus area compared to S82 (*p* = 0.016). No wild strains showed a significant reduction in area of DsRed shoots, but two wild strains showed a significant decrease in GFP callus compared to the control (Table S6).

## DISCUSSION

Low rates of genetic transformation remain a major bottleneck for research and biotechnology in most woody species. In this study, we sought to address this challenge by screening a phylogenetically diverse library of wild agrobacterial strains to identify candidates capable of high rates of transformation or regeneration (TR) across multiple woody species. The use of a high-throughput phenotyping platform enabled characterization of these strains at scale, allowing us to identify links between virulence plasmid architecture, chromosomal backgrounds, and TR phenotypes following AMT. Our results suggest that some wild agrobacterial strains, once disarmed, could be used to improve TR outcomes, depending on the plant genotype, strain, and interactions thereof. We also showed that the effects of AS induction in different strains varied widely, and strongly interacted with plant genotype.

Our large-scale first screen in hybrid 717-1B4 (‘717’, *Populus tremula* x *Populus alba*, female clone) indicated that transformation efficiency was influenced by both plasmid type and species-level taxonomy. While certain genetic backgrounds were overrepresented within the set of agrobacteria tested, primarily due to the number of types available within the larger collection, care was taken to maximize the diversity of strains tested (Table S7). Strikingly, strains harboring a Ti Ia, Ti Ib, or Ri III virulence plasmids showed the greatest transformation efficiency (Fig. 2, S1A). At the species level, *Agrobacterium fabrum*, *Rhizobium rhizogenes*, and *Agrobacterium tumefaciens* strains produced the highest transformation efficiencies (Fig. 2, S1B). Although these broad taxonomic trends can be useful for predicting whether an agrobacterial strain is likely to perform well in a new woody host, we also observed instances where strains with favorable genetic backgrounds still performed poorly. For example, in our first 717 screen, M56/79 (Ti Ib, *A. tumefaciens*) had a transformation efficiency of 44.4% while the genetically-similar G9/79 (Ti Ib, *A. tumefaciens*) failed to produce transgenic callus (Fig. 2).

The second screen in 717 focused on high- and low-performing strains, which were selected for replication at increased depth to further investigate observed trends in transformation efficiency. Most strains showed similar classification of their transformation efficiency in the first and second screen (Fig. S2). We coupled transformation efficiency to regeneration by performing a PCA of five TR response phenotypes and showed that similar trends exist for virulence plasmid and species-level trends (Fig. 4A, 4B). Investigating this further, a nested linear mixed-effects type II ANOVA showed that the agrobacterial species background had a significant effect on transformation efficiency, accounting for 28.71% of total variance (Table 1). Virulence plasmid type accounted for 11.77% of total variance, however, fell short of the 5% threshold of statistical significance (*p* = 0.08, Table 1). Both plasmid and chromosome fixed effects were suggestive, but non-significant, for the total shoot area response at *p* = 0.07 and *p* = 0.08, respectively (Table 1). Overall, our results suggest that agrobacteria phylogeny plays a major role in transformation capacity for specific host plants.

The high transformation rate observed for C58 may be due, in part, to historical optimization of transformation protocols for genotype 717 using disarmed derivatives of this strain background. The 717 hybrid *Populus* genotype used in this study is known to be highly susceptible to disarmed derivatives of C58, which were extensively used during the development of 717 as a model transformation system (Leple et al. 1992). Additionally, the binary vectors used in this study contained the canonical border sequences from C58. In fact, almost all T-DNA delivery binary vectors utilize the canonical C58 border sequences for VirD2 recognition (Lee & Gelvin 2008), and a study that swapped the C58 border sequences for the native border sequences of the strain showed an increase in transformation efficiency (Li et al. 2026).

In comparison to C58’s performance, N33/94 (Ti Ib, *A. fabrum*) and O54/95 (Ti Ia, *A. radiobacter*) emerged as promising strains for efficient T-DNA delivery in 717. Their transformation efficiencies were not significantly different than C58, and N33/94 outperformed this standard in both total shoot and GFP shoot development, although only statistically supported for the former (Fig. 3A, 3B, 3C). N33/94 produced phenotypically-normal looking transgenic shoots in the absence of plant growth hormones, suggesting its T-DNA genes may be responsible for promoting cells distal to the gall to regenerate (Fig. 5A). Interestingly, strains IL30, M56/79, and 13-2099-1-2 (Ti Ib) showed lower transformation efficiency but increased total shoot area compared to C58 (Fig. 3A, 3B). Altogether, this suggests some strains can promote the regeneration of shoots without exogenous hormones in the tissue culture medium, thereby extending their utility to include stimulating organogenesis following AMT—and are of potential value for “altruistic” transformation systems (Goralogia et al. 2025a).

Our screens across multiple woody species and genotypes showed mostly similar top-performing strains as observed for our initial screens with 717, with some unexpected and notable strain-by-genotype transformation rate interactions. Many of the top performers in hybrid *Populus* genotype 353-53 (‘353’, *Populus tremula* x *Populus tremuloides*, male clone), black cottonwood genotype SKWB-24-2 (*Populus trichocarpa*), and hybrid *Eucalyptus* genotype 45-1 (*Eucalyptus grandis* x *Eucalyptus urophylla*) displayed preference towards sub-groups of the Ti I virulence plasmid type. However, strain K224 (Ti III) opposed this trend in SKWB-24-2, showing efficient transformation rates in this difficult species (Fig. 6B). K224 displayed the strongest levels of host specificity towards this genotype; when tested in other species and genotypes, it generally performed poorly. Hybrid *Eucalyptus* genotype 45-1 displayed higher levels of susceptibility, with the top strain, Di1411, producing an impressive rate of over 75% of explants containing GFP callus. *Eucalyptus* regeneration is notoriously difficult, yet surprisingly another hybrid *Eucalyptus* genotype SP7 (*Eucalyptus grandis* x *Eucalyptus urophylla*) was able to form GFP shoots 11 months after transformation with strain 13-2099-1-2 (Fig. 5C). These results indicate that certain strains are advantageous for generating transgenic tissue in historically recalcitrant species.

We studied the effect of chemical induction by AS across two hybrid *Populus* genotypes to assess the extent of induction x strain x genotype interaction; AS is routinely used as a chemical inducer of virulence in plant transformation (Niazian et al. 2017; Tiwari et al. 2022). The results of a three-way type III ART-ANOVA demonstrated that the strain identity, tree genotype, and their interaction had the greatest effect on transformation efficiency after accounting for other effects (Table 2). Similar strain-by-host genotype interactions have been described in the model organism *Arabidopsis thaliana*, as well as in other species where multiple agrobacteria strains have been tested (Ghedira et al. 2013; Desmet et al. 2019; Alabed et al. 2024; Lopez-Agudelo et al. 2026). While all effects and their interactions were significant, terms containing AS had a lower effect size compared to those without, indicating that the effect of strain or tree genotype is greater than that of chemical induction on transformation efficiency (Table 2). However, it still appeared that AS induction, on average, improved transformation efficiency across the strains tested (Fig. 7).

Some agrobacteria strains have been known to spur the adventitious development of shoots (Garfinkel et al. 1981; Brasileiro et al. 1991). Utilizing the ability of these wild isolates to promote shoot organogenesis, we evaluated their use in a co-transformation strategy similar to that described by Goralogia et al. (2025a) by mixing wild strains with a disarmed laboratory strain to measure the effect on transgenic shoot regeneration. A laboratory standard strain, AGL-1, delivered a DsRed reporter gene while the various wild strains delivered a GFP reporter gene to characterize which tissues received their T-DNA from which isolate (Fig. S3). We sought to determine if wild strains could promote the regeneration of shoots containing the T-DNA from a disarmed laboratory strain when compared to a validated S82 control. Surprisingly, this control produced a small amount of shoots, likely due to the explant source being stem internodes compared to leaf explants where S82 exhibited higher activity in a previous study (Goralogia et al. 2025a). Strains IL30, N40/94, and N2/73 showed a significant increase in the regeneration of transgenic DsRed shoot area compared to the S82 control (Fig. 8B). This synergistic effect suggests that these strains may contain T-DNA genes that promote distal shoot regeneration while undergoing minimal competition with the disarmed AGL-1 strain. Wild strains that promoted shoot regeneration in the second 717 screen but not in mixed strain co-transformation (M56/79, N33/94, 13-2099-1-2) may have had an inhibitory effect when combined with AGL-1. Virulence inhibition and bacterial competition from mixing strains is well known (New and Kerr 1972; Wu et al. 2019; Alamos et al. 2025). Future investigations should prioritize using oncogenes and reporter genes in isogenic backgrounds to limit these confounding effects.

The strains and AS treatment effects identified in this study, and knowledge of their genotype-specific interactions, should provide useful new tools and knowledge for overcoming recalcitrance to plant transformation in diverse plant species (King et al. 2026). Importantly, the strong strain-by-genotype interactions observed in this study suggest that a single agrobacterial strain is unlikely to provide efficient transformation and regeneration outcomes across a wide range of plant species or genotypes. Instead, developing a collection of strains tailored to specific plant species and/or genotypes appears to be the most effective strategy for using agrobacteria to help overcome transformation barriers. This approach has already seen promise with the disarmament of strain K599 for soybean (*Glycine max*) transformation and disarmament of strain A4 for transient expression via agroinfiltration in solanaceous plants (Mankin et al. 2007; Lopez-Agudelo et al. 2026). The most effective strains identified in this study suggest promising avenues for transformation of woody dicot species, and the most promising strains have begun to be disarmed in our laboratory using the AGROtools cloning toolkit and are available upon request (Willig et al. 2026). The development of diverse engineered agrobacteria strains, including means for further improvement, should help to increase the accessibility of transformation as a research and biotechnology tool in diverse species.

## ACKNOWLEDGEMENTS

We thank program managers Dana Howe and Robert Alba for assistance with facilities, maintenance, and coordination of regulatory and safety compliance. We also thank the following student workers for their involvement in plant tissue culture, media preparation, and image acquisition: Abigail Cross, Henry Flaherty, Lillian George, Emma Johnson, and Catherine Vawter. Dr. Alexandra Weisberg advised on agrobacteria taxonomy and strain collection. Dr. Jeff Chang and colleagues helped us acquire the strains used. Cursor (version 3.32), powered by several artificial intelligence (AI) models, was used to assist in code generation for data processing pipelines, statistical analyses, and plot generation, as well as for editing of manuscript text. This work was supported by the National Science Foundation’s Plant Genome Research Program (award number: 2424938), and hybrid *Eucalyptus* studies by the GREAT TREES Research Cooperative at Oregon State University.

## AUTHOR CONTRIBUTIONS

ZH, GSG and SHS designed the study. Transformation experiments and data collection logistics were performed by CM, EP, PW and CR. Cloning of constructs was performed by ZH and GSG. Insertion of binary vectors into wild strains was performed by ZH, PW, and CR. Results were analyzed and interpreted by ZH, CW, JA, SHS and GSG with input from other authors. ZH, GSG and SHS wrote the manuscript, and ZH prepared figure illustrations. All authors contributed revisions.

## SUPPLEMENTARY MATERIAL

figures_supplemental_v3.91.pdf

Supplemental_file_Tables_S1-S9.xlsx

## DATA AVAILABILITY STATEMENT

The raw data that support the findings of this study are available from the corresponding author upon request and statistical outputs are contained in the supplementary material of this article. All strains and plasmids used in this study will be made available upon request.

