## Supplementary Figures for "Screening of diverse wild agrobacteria identifies strains that support high levels of plant transformation and shoot regeneration"

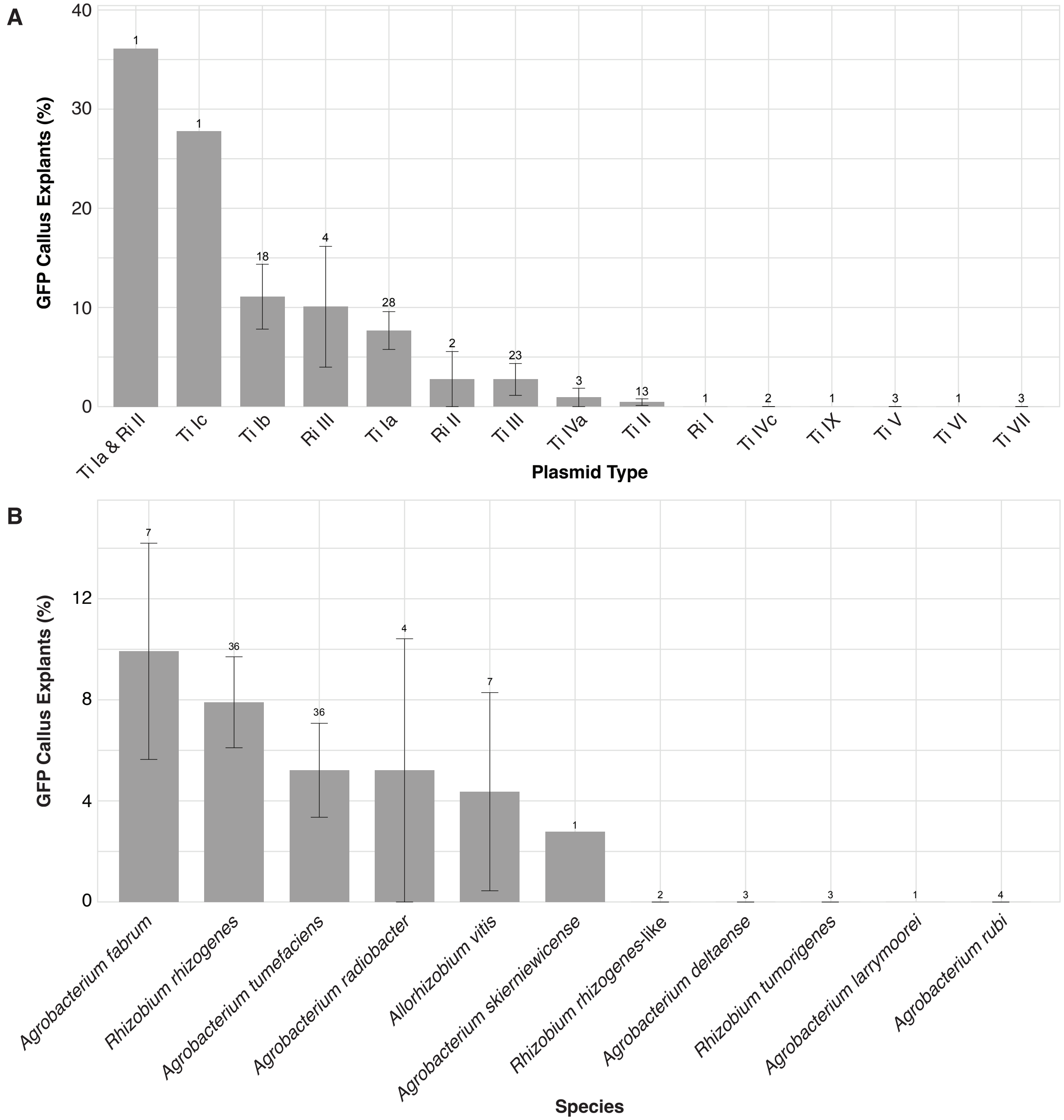


**Figure S1.** Transformation efficiency of plasmid-level and species-level groups of 104 wild agrobacteria strains in the first screen of hybrid 717-1B4 (*Populus tremula* x *Populus alba*, female clone). The average percentage of explants containing GFP callus ± standard error in all plasmid-level and species-level groups shown with number of strains in each phylogenetic classification above. Plasmid and species designations based on Weisberg et al. 2020. **A)** Transformation efficiency of wild strains grouped by their plasmid type. **B)** Transformation efficiency of wild strains grouped by their species-level identity.

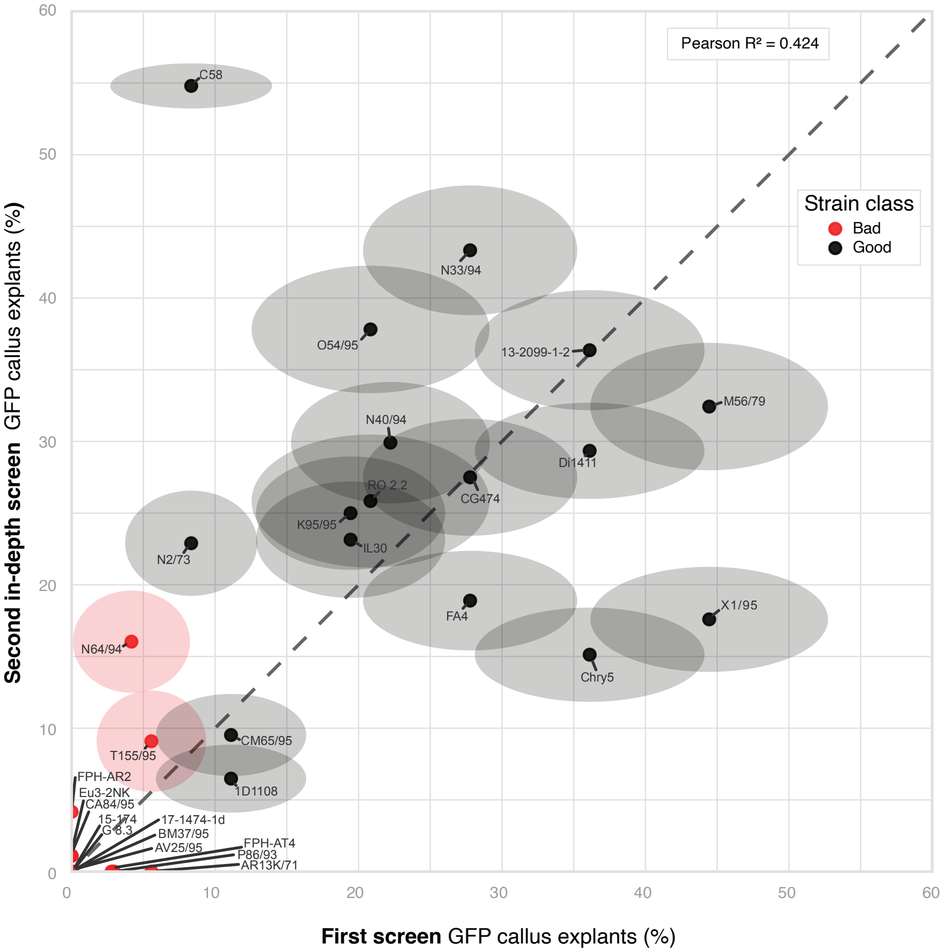


**Figure S2.** Scattergram of transformation efficiency between strains tested in first agrobacteria screen and second in-depth screen in hybrid 717-1B4 (Populus tremula x Populus alba, female clone). Transformation efficiency is measured as the average percentage of explants containing GFP callus (center dot) ± standard error (transparent bubble). Identity of each strain is shown with connecting line. Strain class determined based on first screen mean transformation efficiency (bad < 7.5%, good > 7.5%). Data collected 10 weeks after transformation.

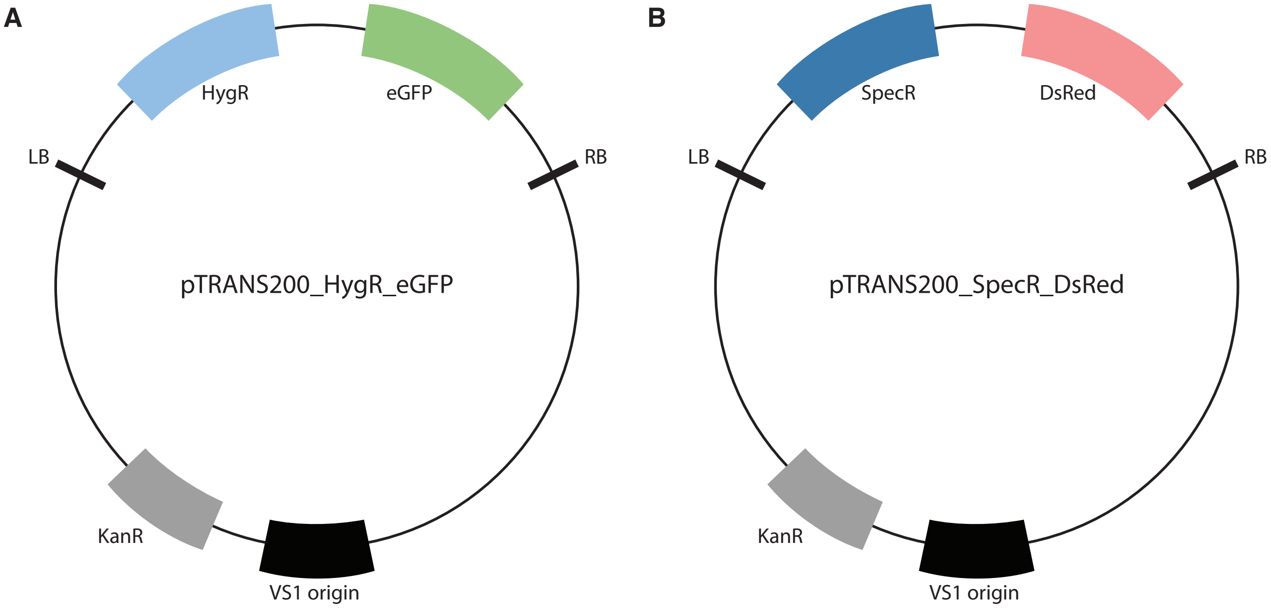


**Figure S3.** Maps of binary plasmids used in wild agrobacteria and co-transformation experiments. Both plasmids use a VS1 origin with Kanamycin resistance bacterial selectable marker based on a cloning toolkit from Čermák et al. (2017). **A)** Binary plasmid used for wild agrobacteria strains in all experiments featuring a pNos::HygR::nosT (HygR) Hygromycin resistance plant selectable marker and p35S::eGFP::35ST (eGFP) green fluorescent protein plant visual reporter. **B)** Binary plasmid used in laboratory strain AGL-1 for the co-transformation experiment featuring a Spectinomycin resistance plant selectable marker (SpecR) and red fluorescent protein plant visual reporter (DsRed) provided by Corteva.
